# CD14+ monocytes from a subgroup of patients with post-acute sequelae of COVID-19 exhibit tumor-associated macrophage-like gene expression

**DOI:** 10.64898/2026.12.11.773131

**Authors:** Hyunmin Koo, Casey D. Morrow

## Abstract

Individuals with post-acute sequelae of SARS-CoV-2 infection (PASC) may exhibit persistent activation of innate immune and myeloid-cell populations following acute infection. To further characterize the myeloid compartment in PASC, we compared gene-expression profiles in peripheral blood CD14+ monocytes from 38 individuals across four publicly available single-cell RNA-sequencing datasets. Individual samples were first analyzed using Azimuth to identify CD14+ monocytes, followed by individual-level gene-expression comparisons with CD14+ monocytes from 10 healthy control subjects. Heatmap analysis was used to visualize CD14+ monocyte gene-expression patterns across the four cohorts. Subsequent gene-overlap analysis identified a subgroup of 14 PASC patients, consisting of 12 individuals from Yin et al. and two individuals (CVD3 and CVD9) from Li et al., with 1,031 genes identified using an overlap criterion of log2 fold-change (log2FC) > 2 in at least one individual from each of the two contributing cohorts. Strikingly, using more stringent selection criteria of log2FC ≥ 2 across all 14 PASC patients, we identified 127 shared genes, highlighting a distinct transcriptional signature in circulating CD14+ monocytes from this subgroup.

Recent studies suggest that severe SARS-CoV-2 infection may be associated with long-term inflammatory and immune alterations that could promote microenvironments for reactivation of dormant tumors. Comparison of the gene-expression profiles from the 14 PASC patient subgroup with angiogenic TAM (Angio-TAM) and lipid-associated TAM (LA-TAM) gene signatures described in lung cancer studies, using 8 breast cancer TAM samples for comparison, identified 17 shared genes based on patterns of increased expression. Gene Ontology (GO) enrichment analysis of these 17 genes identified 201 enriched GO Biological Process terms (Benjamini-Hochberg-adjusted p < 0.05). These terms were summarized into five broad biological themes: innate immune signaling, myeloid-cell activation, immune-cell migration and chemotaxis, phagocytosis and antigen processing, and lipid metabolism. Collectively, these findings identify a subset of PASC patients from two independent studies with circulating CD14+ monocytes that share transcriptional expression patterns with TAM-associated programs, highlighting a distinct myeloid transcriptional phenotype that warrants further investigation into its biological and long-term clinical significance.

## Introduction

Post-acute sequelae of SARS-CoV-2 infection (PASC) refer to new, recurrent, or persistent health problems that arise or continue following acute SARS-CoV-2 infection [1-4]. PASC can affect multiple organ systems and manifest as symptoms ranging from mild to severe and debilitating [5]. It is estimated that approximately 10-35% of individuals infected with SARS-CoV-2 develop PASC [4]. Clinical manifestations include fatigue, cognitive impairment (“brain fog”), gastrointestinal disturbances, myalgia, and cardiorespiratory symptoms such as shortness of breath, chronic cough, chest pain, and tachycardia [2]. Recent experimental studies have raised the possibility that severe SARS-CoV-2 infection may influence the behavior of pre-existing dormant malignant cells, including those of breast and lung origin [6, 7]. Although the underlying mechanisms remain poorly understood, experimental evidence suggests that infection-associated inflammatory and immune changes may create tissue microenvironments that could facilitate the reactivation of dormant tumor cells [6, 7].

Persistent activation of innate immune and myeloid-cell populations has been reported in individuals with PASC [8-10]. Previous studies have demonstrated that viral infections, including SARS-CoV-2 infection, can induce long-lasting innate immune memory through epigenetic remodeling of hematopoietic stem cells and myeloid progenitors [11-17]. To investigate persistent transcriptional alterations in circulating CD14+ cells from PASC patients, we developed a computational approach to analyze the expression of human endogenous retroviruses (HERVs) using publicly available single-cell RNA sequencing (scRNA-seq) datasets [18]. This method enables genome-wide analysis of HERV expression at the level of individual patients. Using four independent PASC peripheral blood mononuclear cell (PBMC) datasets, we identified co-expression of HERV loci and neighboring host gene transcripts in CD14+ cells from individual PASC patients [19]. Analysis of 12 individuals from the Yin et al. cohort, sampled approximately eight months after SARS-CoV-2 infection, revealed extensive sharing of expressed HERV loci among CD14+ cells across all 12 individuals [20]. Because of the short lifespan of normal circulating monocytes and their continual migration into tissues, it is unlikely that monocytes generated during the acute phase of infection would remain in circulation eight months later [21]. Importantly, previous studies have shown that SARS-CoV-2 infection can promote long-lasting epigenetic reprogramming of hematopoietic stem and progenitor cells, providing a plausible mechanism for the sustained generation of myeloid cells with altered transcriptional profiles long after acute infection [17, 22].

Given recent evidence suggesting a potential association between severe SARS-CoV-2 infection and the reactivation of dormant malignant cells, we further investigated whether circulating CD14+ cells from individuals with a history of SARS-CoV-2 infection exhibit transcriptional features associated with tumor-associated macrophages (TAMs) [23-25]. To address this question, we analyzed PBMC datasets from four independent cohorts and compared their gene-expression profiles with previously described signatures of angiogenic TAMs (Angio-TAMs) and lipid-associated TAMs (LA-TAMs) identified in lung cancer studies, together with gene-expression profiles of TAMs from breast cancer tumor samples [23, 24]. Our analysis identified a subgroup comprising 12 PASC patients from the Yin et al. cohort and two of eight PASC patients (CVD3 and CVD9) from the Li et al. cohort, all of whom shared a transcriptional signature of 127 genes with log2FC ≥ 2 across all 14 individuals. Further comparison with TAM-associated signatures identified 17 unique genes showing overlapping patterns of increased expression between this subgroup and breast cancer TAM samples [7, 26-28]. Gene Ontology (GO) Biological Process enrichment analysis of these 17 genes revealed enrichment of biological processes related to innate immune and inflammatory signaling, myeloid-cell activation, immune-cell migration and chemotaxis, phagocytosis and antigen processing, and lipid and cholesterol metabolism. These findings provide a framework for investigating potential links between post-SARS-CoV-2 myeloid-cell alterations and macrophage-associated programs observed in tumor microenvironments [6, 7].

## Results

Previous studies have described four independent publicly available single-cell RNA sequencing (scRNA-seq) datasets consisting of 38 individuals with PASC [26-29]. To determine whether these individuals exhibit shared transcriptional alterations in circulating myeloid cells, we used Azimuth-based identification of CD14+ cells and analyzed gene expression in each individual relative to that in CD14+ cells from 10 healthy controls from 3 independent studies. In our previous studies, we identified 12 PASC patients from Yin et al. who shared patterns of HERV loci transcription in CD14+ monocytes [19, 20]. To examine individual-level gene-expression differences, we calculated log2FC values for each sample relative to the median expression of CD14+ monocytes from 10 healthy controls, rather than performing conventional two-group differential expression analysis. An example of the resulting individual-level gene-expression scores, including log2FC and robust z-scores, is provided in **S1 Table**. We generated a heatmap of the top 50 genes with the highest mean log2FC in the 12 individuals from the Yin et al. cohort (PASC12) and compared their expression patterns with those of individuals from the other cohorts (**Figure 1**).

**Figure 1.**
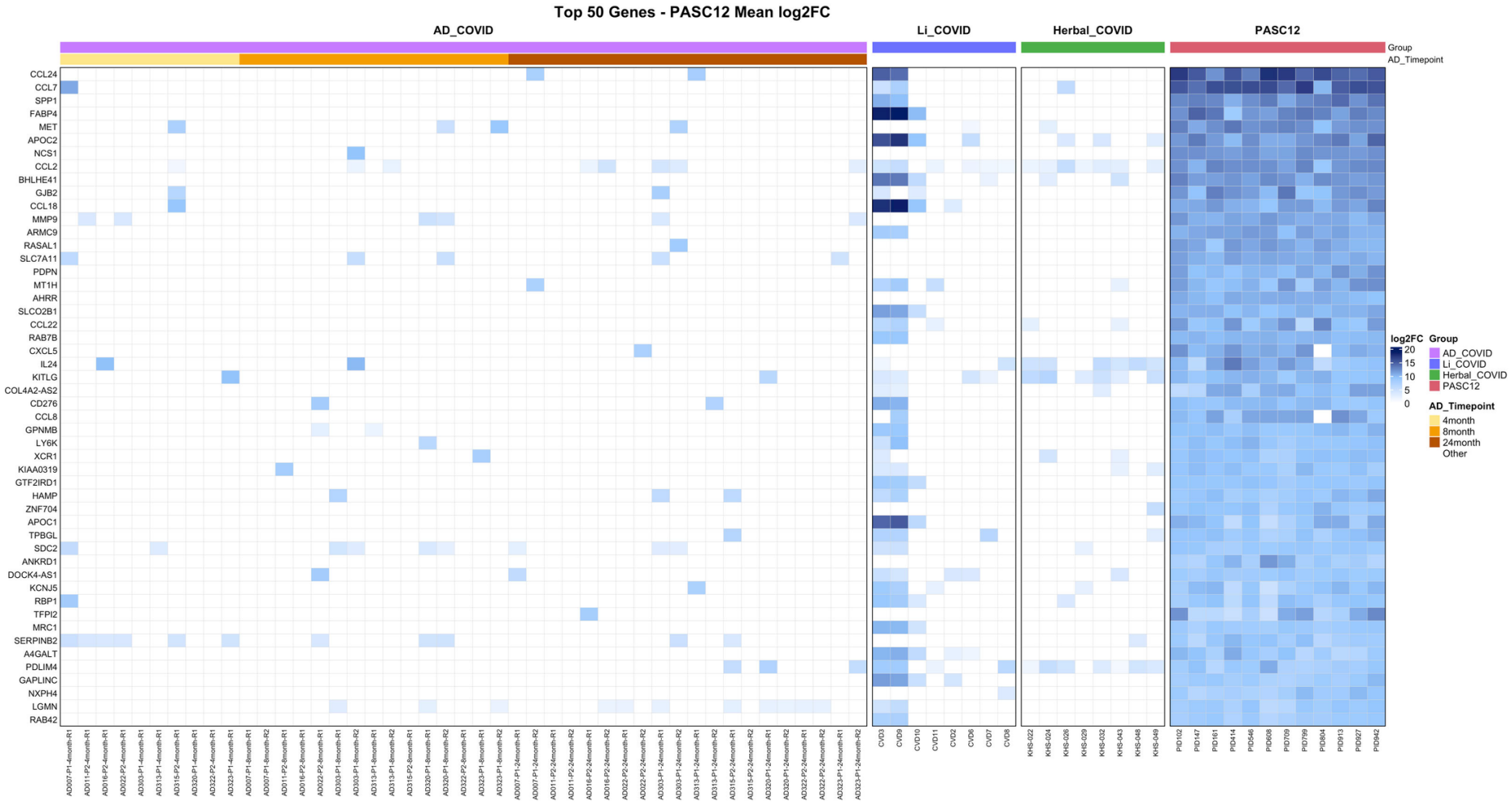
Heatmap of the top 50 genes in PASC12 CD14+ monocytes across 4 PASC cohorts. Heatmap showing the 50 genes with the highest mean log2FC in CD14+ monocytes from 12 individuals in the Yin et al. cohort (PASC12). Expression levels of the same 50 genes were compared across four independent cohorts: Phetsouphanh et al. (AD_COVID), Li et al. (Li_COVID), Prazanowska et al. (Herbal_COVID), and Yin et al. (PASC12). Genes are displayed in rows and individual samples in columns, including repeated samples collected at different time points from individuals in the Phetsouphanh et al. cohort. Darker blue indicates higher log2FC values, whereas white indicates lower values. The upper annotation bars indicate cohort membership and sampling time points. Complete gene-level comparison results for all analyzed genes, including mean log2FC values and statistical results, are provided in **S2 Table**.

Overall, we found a pattern of increased gene expression across PASC12 samples, compared to the expression in the other cohorts, which was more variable and generally limited to subsets of genes and samples. A notable exception was the observation that two of the eight PASC patients (CVD3 and CVD9) from Li et al. showed expression patterns similar to those of PASC12 [29]. Gene-level comparisons between PASC12 and the remaining 26 individuals identified 2,122 of 12,291 genes (17.3%) with statistically significant differences in log2FC values, including 1,891 genes with higher mean log2FC values and 231 genes with lower mean log2FC values in PASC12 (Benjamini-Hochberg-adjusted p-value range 0.05 to 10^-6^; **S2 Table)**.

To further investigate shared gene-expression patterns between the PASC12 patients from the Yin et al. cohort and CVD3 and CVD9 from the Li et al. cohort, we used an UpSet analysis (**Figure 2**).

**Figure 2.**
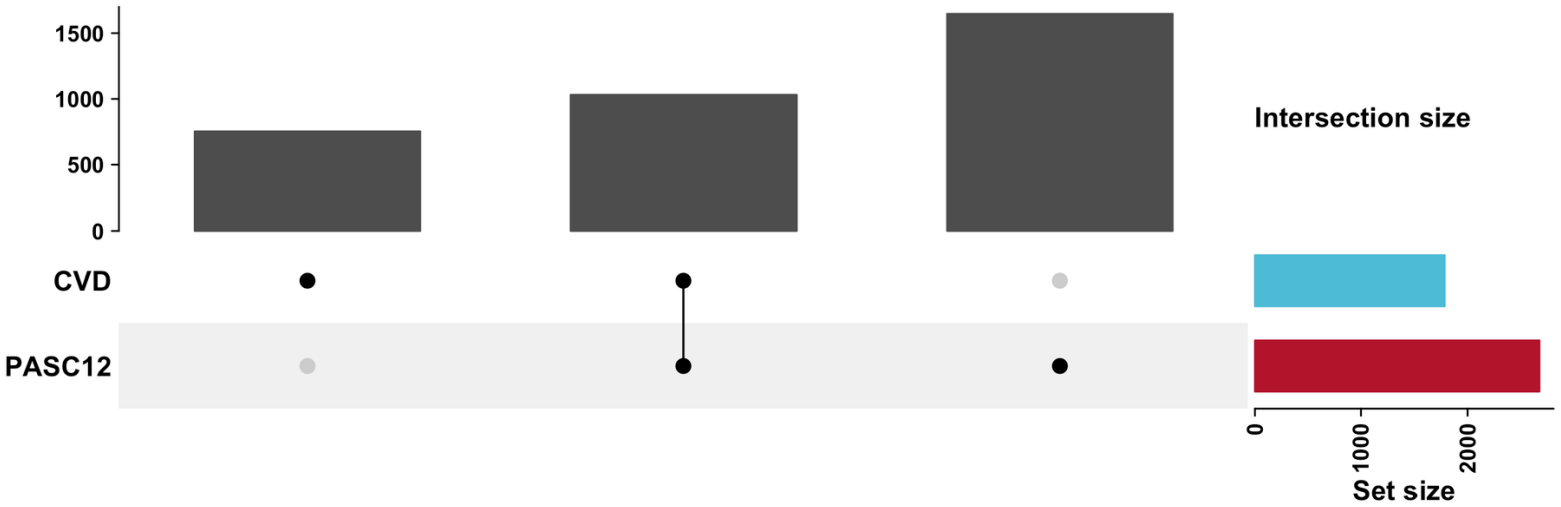
Comparison of gene-expression profiles in CD14+ monocytes between PASC12 and CVD3/CVD9. UpSet plot showing the overlap of genes between two groups comprising 14 individuals: 12 PASC individuals from Yin et al. (PASC12) and CVD3 and CVD9 from Li et al. (CVD3/CVD9). For this analysis, genes with log2FC > 2 relative to the median expression of 10 healthy PBMC controls in at least one individual from each group were considered shared. Vertical bars indicate the number of genes unique to each group (PASC12 or CVD3/CVD9) or shared between groups. The colored horizontal bars indicate the total number of genes in each group (the corresponding gene list is provided in **S3 Table**).

We found substantial sharing in expressed genes between PASC12 and CVD3 and CVD9, identifying 1,031 genes with log2FC > 2 in at least one individual from each of the two groups (**S3 Table**). Strikingly, further filtering of the individual-level log2FC matrix identified 127 genes with log2FC ≥ 2 in all 14 PASC patients. The 127 genes were identified in PASC12 and CVD3 and CVD9, with the remaining six PASC patients from the Li et al. cohort showing log2FC values of 0.00 in the analyzed matrix (**S4 Table**). These results demonstrate that a subset of individuals with PASC, identified in two independent studies, share an extensive transcriptional signature in circulating CD14+ monocytes.

Previous studies have suggested that in some rare instances, severe SARS-CoV-2 infection may induce persistent inflammatory and immune alterations that could influence tumor-associated processes [6, 7]. Since the circulating CD14+ monocytes from the PASC patients in the Yin et al. cohort and CVD3 and CVD9 from the Li et al. cohort (hereafter referred to as the PASC 12/3/9 transcriptional subgroup) represent a subset of patients with a history of SARS-CoV-2 infection, we investigated whether they shared gene-expression patterns with tumor-associated macrophages (TAMs), which are known to contribute to a tumor microenvironment that supports tumor growth and progression [23-25]. To address this question, we used published gene signatures associated with lipid-associated TAMs (LA-TAMs) and angiogenic TAMs (Angio-TAMs) from lung cancer studies [23, 24]. In addition, we analyzed a publicly available breast cancer scRNA-seq dataset comprising TAMs from eight tumor samples to provide an independent comparison [30].

Using a log2FC ≥ 2 threshold, we identified shared patterns of increased gene expression among Angio-TAM-associated genes in breast cancer (BC) TAM samples and the PASC 12/3/9 transcriptional subgroup (**Figure 3)**. We identified 6 genes with log2FC ≥ 2 in all 8 individual BC TAM samples and all 14 individuals in the PASC 12/3/9 subgroup.

**Figure 3.**
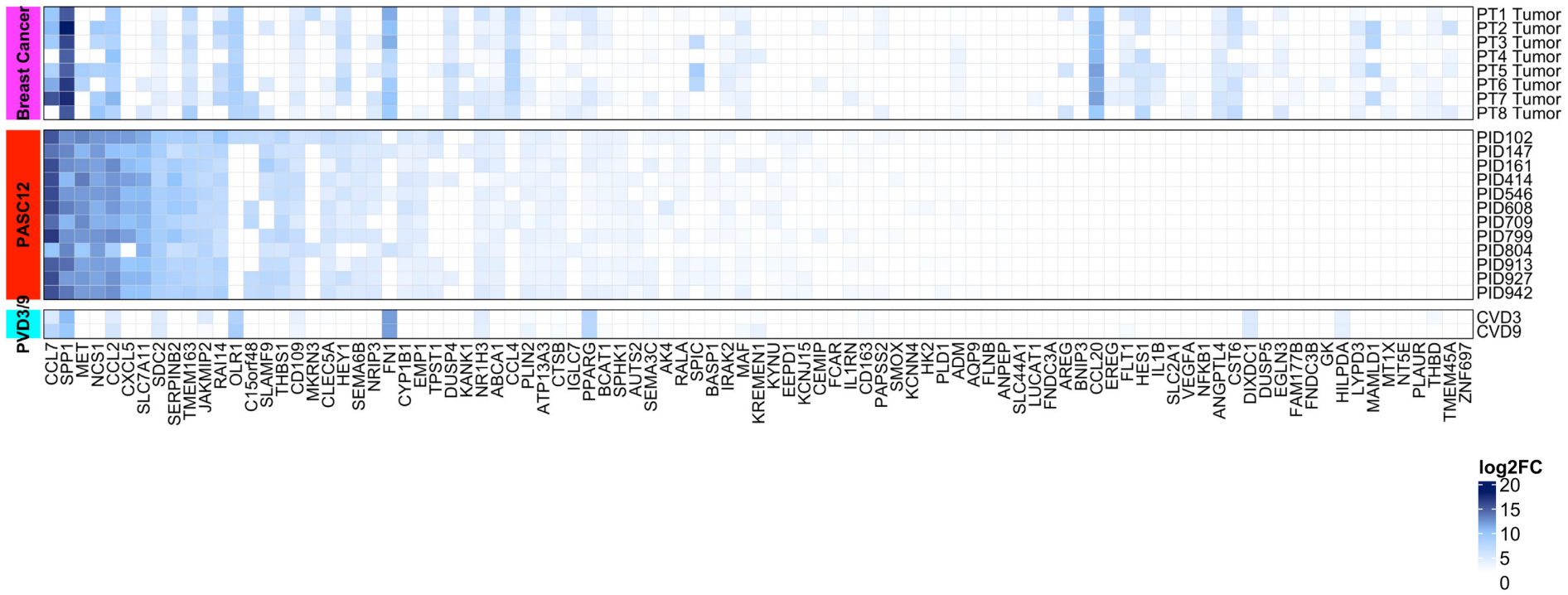
Angio-TAM-associated gene-expression patterns in breast cancer TAMs and the PASC 12/3/9 transcriptional subgroup. Heatmap showing individual log2FC values of Angio-TAM-associated genes, using a log2FC ≥ 2 threshold to identify increased expression, across eight breast cancer tumor samples, 12 PASC samples (PASC12), and CVD3 and CVD9. Genes are displayed in columns and individual samples in rows. Genes were ordered by decreasing mean log2FC in PASC12. Darker blue indicates higher log2FC values, while white represents values below the threshold (log2FC < 2) or missing values. Six Angio-TAM-associated genes met the log2FC ≥ 2 criterion across all 22 samples and are listed in **S5 Table**.

Furthermore, 5 of the remaining 6 PASC patients from Li et al. had no Angio-TAM-associated genes meeting the log2FC ≥ 2 threshold. Among these genes, CCL2 showed significantly lower log2FC values in the remaining 6 Li et al. samples compared with the combined group of 8 BC TAM samples and the PASC 12/3/9 subgroup (two-sided exact Wilcoxon rank-sum test, p = 5.31 x 10^-6^; **S5 Table**). Similarly, we observed shared patterns of increased expression among LA-TAM-associated genes in BC TAM samples and the PASC 12/3/9 transcriptional subgroup (**Figure 4, S6 Table**).

**Figure 4.**
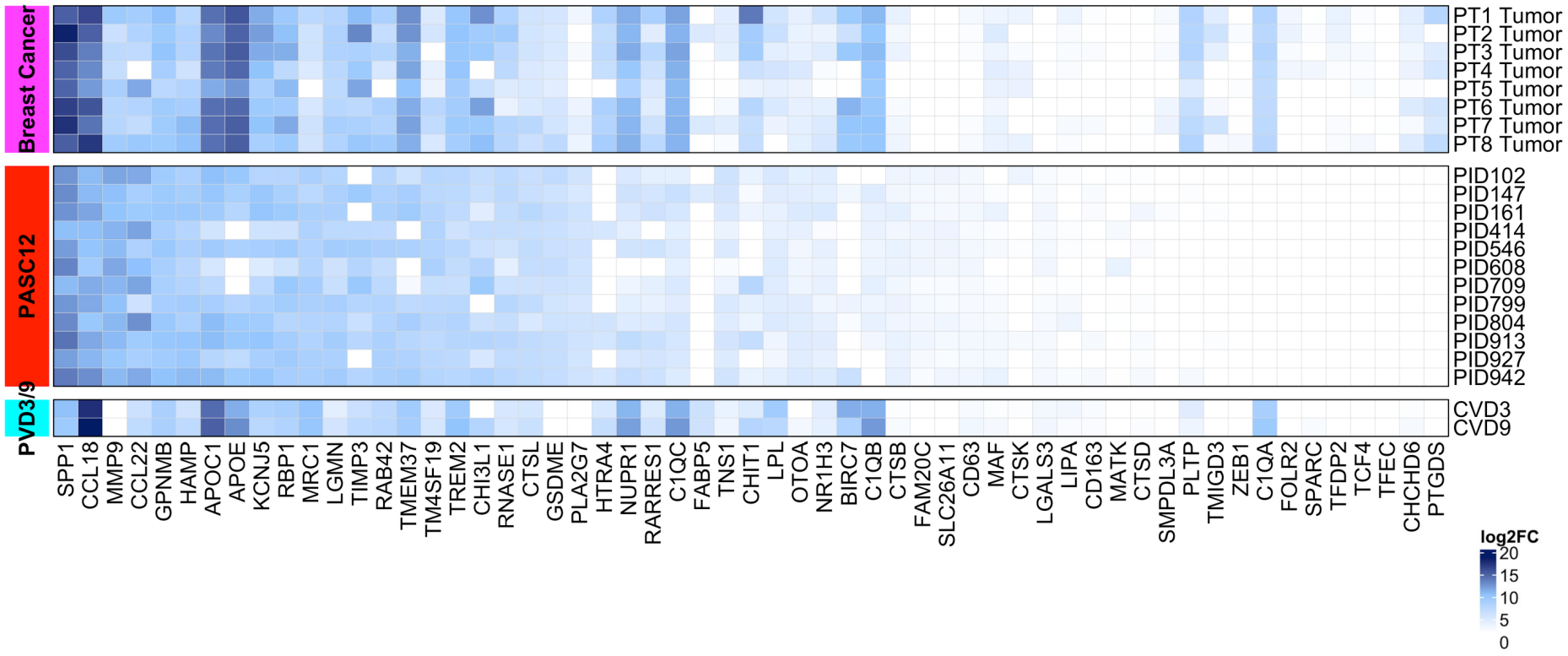
LA-TAM-associated gene-expression patterns in breast cancer TAMs and the PASC 12/3/9 transcriptional subgroup. Heatmap showing individual log2FC values of LA-TAM-associated genes, using a log2FC ≥ 2 threshold to identify increased expression, across eight breast cancer tumor samples, 12 PASC samples (PASC12), and CVD3 and CVD9. Genes are displayed in columns and individual samples in rows. Genes were ordered by decreasing mean log2FC in PASC12. Darker blue indicates higher log2FC values, while white represents values below the threshold (log2FC < 2) or missing values. Thirteen LA-TAM-associated genes met the log2FC ≥ 2 criterion across all 22 samples and are listed in S6 Table.

Among these genes, C1QC showed significantly higher log2FC values in the combined group of 8 BC TAM samples and the PASC 12/3/9 subgroup than in the remaining 6 Li et al. samples (two-sided exact Wilcoxon rank-sum test, p = 5.31 x 10^-6^). We found that 1 of the 6 PASC patients from Li et al. had no LA-TAM-associated genes meeting the log2FC ≥ 2 threshold, while the other 5 generally showed lower log2FC values for these genes than the BC TAM samples and the PASC 12/3/9 subgroup. Comparison of BC TAM samples with the PASC 12/3/9 transcriptional subgroup using Angio-TAM- and LA-TAM-associated gene signatures identified 17 unique genes, including six genes from the Angio-TAM comparison and 13 from the LA-TAM comparison (**Figure 5**).

**Figure 5.**
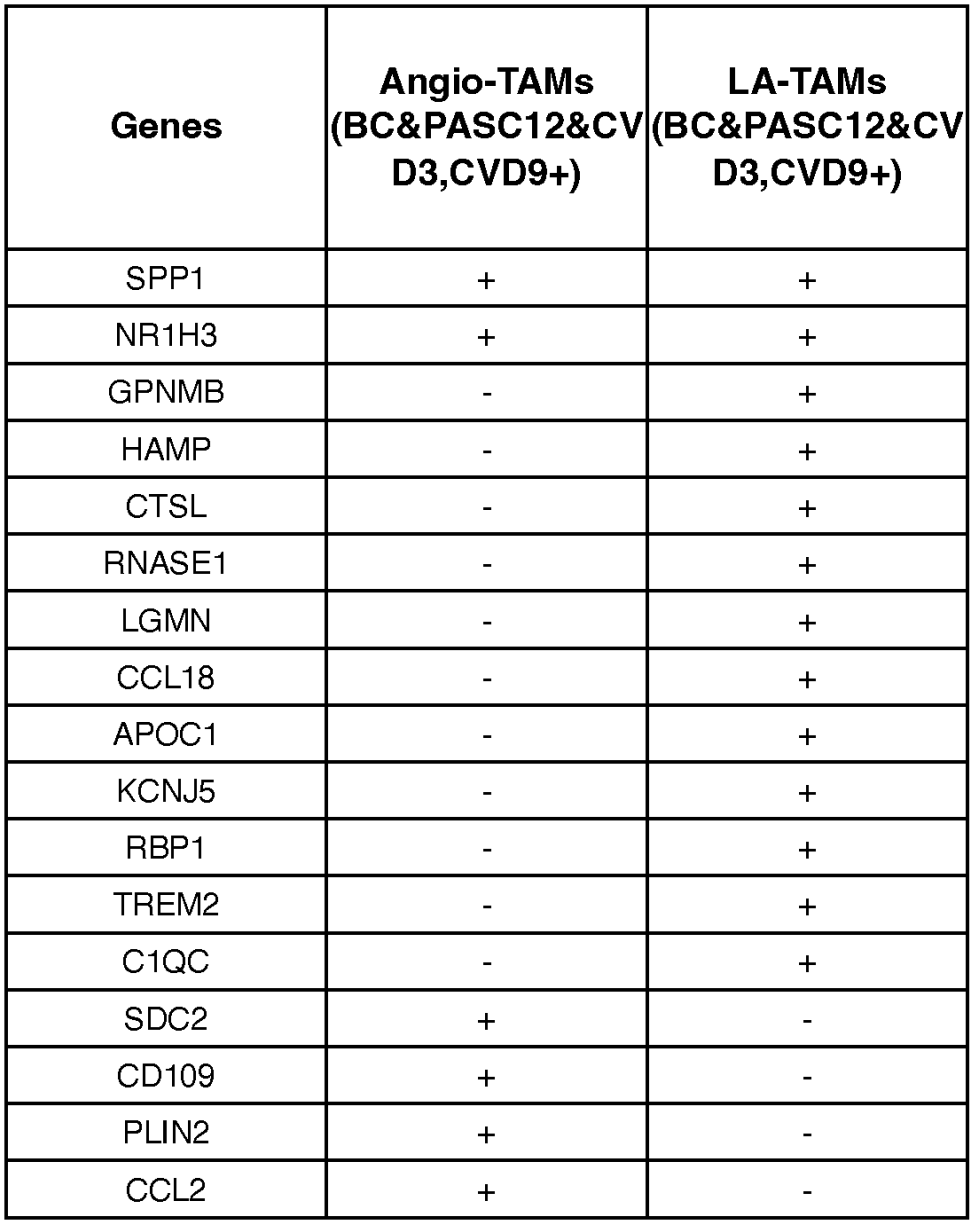
Identification of 17 genes with shared increased expression across the PASC 12/3/9 transcriptional subgroup and breast cancer TAMs. Summary of 17 genes identified through comparisons of gene-expression profiles from PASC12 and CVD3/CVD9 with Angio-TAM and LA-TAM signatures and breast cancer TAM samples. The Angio-TAM and LA-TAM columns indicate genes identified in the corresponding signature-based comparisons involving breast cancer tumor samples, PASC12, and CVD3/CVD9. Plus (+) and minus (−) signs indicate whether each gene met the criteria for the respective comparison. A plus sign indicates that the gene met the log2FC ≥ 2 criterion across all samples in the corresponding TAM signature comparison, whereas a minus sign indicates that it did not meet the criterion for that comparison. These signs indicate membership in the respective comparison-derived gene sets, rather than the direction of gene expression. Six genes were identified in the Angio-TAM comparison and 13 in the LA-TAM comparison, with SPP1 and NR1H3 identified in both.

Two genes, SPP1 and NR1H3, were identified in both comparisons. SPP1 encodes osteopontin, a multifunctional protein involved in tissue remodeling, cell adhesion, and immune regulation, whereas NR1H3 encodes liver X receptor alpha (LXR-α), a nuclear receptor that regulates cholesterol homeostasis, lipid metabolism, and inflammatory responses. The increased expression of these genes in CD14+ monocytes from the PASC 12/3/9 transcriptional subgroup is consistent with gene-expression patterns associated with lipid and cholesterol metabolism, inflammatory regulation, and tissue remodeling. These findings further support transcriptional similarities between circulating CD14+ monocytes from the PASC 12/3/9 transcriptional subgroup and breast cancer TAMs based on Angio-TAM- and LA-TAM-associated gene signatures.

To further explore the biological functions associated with the 17 identified genes, we performed Gene Ontology (GO) Biological Process enrichment analysis and identified 201 significantly enriched GO terms (Benjamini-Hochberg-adjusted p < 0.05) (**S7 Table**). AI-assisted interpretation of these GO terms highlighted five broad biological themes: innate immune sensing and inflammatory signaling, myeloid-cell activation, differentiation, and effector functions, immune-cell migration and chemotaxis, phagocytosis and antigen processing, including humoral and complement immunity, and lipid, cholesterol, and lipoprotein metabolism and transport (**Figure 6**).

**Figure 6.**
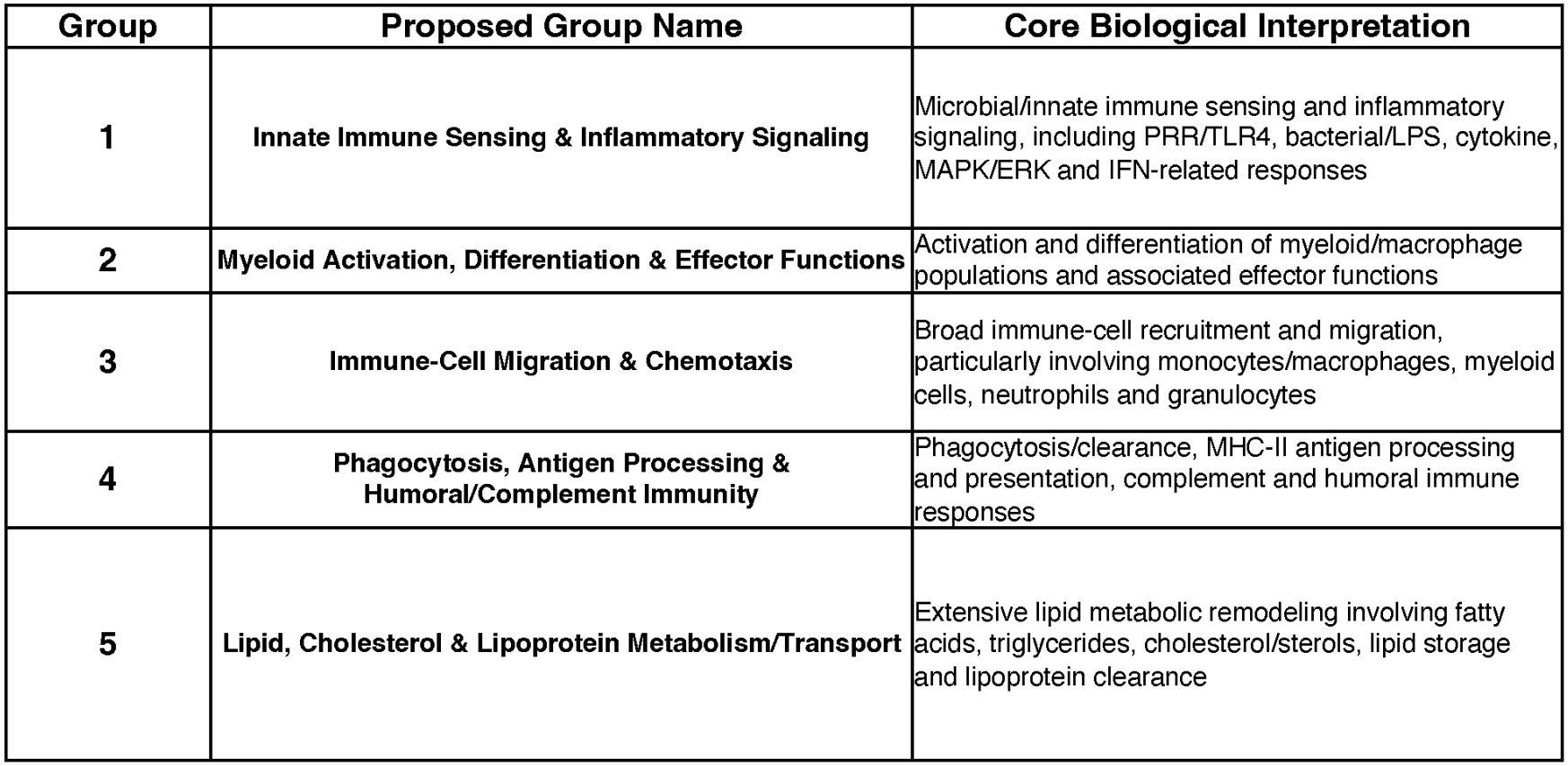
Functional interpretation of enriched GO biological processes associated with 17 genes showing increased expression in both the PASC 12/3/9 transcriptional subgroup and breast cancer TAMs. Enriched GO Biological Process (BP) terms identified from the 17 genes shown in Figure 5 were summarized into five broad biological themes with AI assistance to facilitate interpretation and visualization. The five themes encompass innate immune sensing and inflammatory signaling; myeloid activation, differentiation, and effector functions; immune-cell migration and chemotaxis; phagocytosis, antigen processing, and humoral/complement immunity; and lipid, cholesterol, and lipoprotein metabolism and transport.

Collectively, these findings suggest that circulating CD14+ monocytes in the PASC 12/3/9 transcriptional subgroup share gene-expression patterns with BC TAMs, particularly those associated with innate immune activation, immune-cell migration, and immunometabolic remodeling.

## Discussion

Previous studies have identified multiple molecular and clinical phenotypes among individuals with PASC, underscoring the substantial heterogeneity of the syndrome [17, 29, 31]. Against this background, we identified a shared transcriptional signature comprising 127 genes with log2FC ≥ 2 in circulating CD14+ monocytes from 12 PASC patients in the Yin et al. cohort and two patients (CVD3 and CVD9) in the Li et al. cohort. The extent of this overlap suggests the presence of a distinct molecular signature that is not uniformly observed across PASC patients following SARS-CoV-2 infection and may characterize a biologically meaningful transcriptional subgroup.

What might account for the shared gene-expression pattern among these 14 PASC patients from two independent cohorts? In our previous studies, circulating CD14^+^ mononuclear cells from the 12 PASC patients in the Yin et al. cohort exhibited a transcriptional profile consistent with an increased representation of monocyte-derived macrophage-like cells [19, 20]. Severe SARS-CoV-2 infection has been associated with substantial alterations in the myeloid compartment, including emergency myelopoiesis [17]. Persistent epigenetic reprogramming of hematopoietic progenitors and their myeloid progeny during or following infection may represent a potential mechanism underlying the substantial transcriptional overlap observed across cohorts as well as long-lasting alterations in innate immune-cell function [17, 19]. Collectively, these findings raise the possibility that the PASC 12/3/9 transcriptional subgroup is characterized by altered myeloid transcriptional programs, potentially involving persistent immune dysregulation and processes associated with monocyte-to-macrophage differentiation. The identification of such transcriptionally defined subgroups may help delineate biologically distinct post-infection myeloid phenotypes and provide a framework for future mechanistic studies and potential patient stratification.

Recent studies suggest that respiratory viral infections, including SARS-CoV-2, may under certain conditions promote the reactivation of dormant malignant cells or accelerate tumor growth [6, 7]. Although the mechanisms underlying these observations remain incompletely understood, our findings prompted us to ask whether the transcriptional alterations identified in circulating CD14^+^ mononuclear cells from PASC patients share features with TAMs. To address this question, we compared gene-expression profiles from the PASC 12/3/9 transcriptional subgroup with TAM-associated signatures described in lung cancer and with gene-expression profiles of TAMs from breast cancer tumors. Notably, the PASC 12/3/9 subgroup exhibited transcriptional overlap with both lipid-associated TAM (LA-TAM) and angiogenic TAM (Angio-TAM) signatures including genes showing increased expression in breast cancer TAM samples. LA-TAMs are characterized by altered lipid metabolism and expression of genes involved in lipid uptake, storage, and processing and have been associated with immunosuppressive and tumor-supportive functions within the tumor microenvironment [23, 24]. The increased expression of selected LA-TAM-associated genes in the PASC 12/3/9 subgroup suggests that circulating CD14^+^ mononuclear cells in these individuals share selected transcriptional features with macrophages observed in tumor microenvironments.

Gene Ontology (GO) Biological Process enrichment analysis further highlighted functional associations among the shared genes. The 17 shared genes were associated with enriched GO Biological Process terms involving innate immune sensing and inflammatory signaling, myeloid-cell activation and effector functions, immune-cell migration and chemotaxis, phagocytosis and antigen processing, including humoral and complement immunity, and lipid and cholesterol metabolism and transport. Thus, the shared transcriptional features are associated with several interconnected aspects of myeloid immune regulation and immunometabolic activity. Although these biological processes participate in normal host defense and tissue repair, sustained alterations in these processes, if present, could influence inflammatory, metabolic, and tissue-remodeling environments.

The presence of TAM-associated transcriptional features in circulating CD14^+^ mononuclear cells from the PASC patients does not establish functional equivalence to TAMs. Accordingly, our findings do not demonstrate that PASC directly causes cancer or that the circulating CD14^+^ cells identified here promote tumor development. Instead, they suggest that the PASC 12/3/9 transcriptional subgroup exhibits myeloid transcriptional alterations that warrant further investigation in the context of cancer-associated immune processes. The transcriptional overlap of this signature with LA-TAM and Angio-TAM programs described in lung cancer and with TAM transcriptional profiles from breast cancer raises the possibility that altered myeloid homeostasis following acute SARS-CoV-2 infection may be associated with transcriptional programs resembling those observed in tumor-associated macrophages. Whether these alterations have functional consequences relevant to tumor initiation, progression, recurrence, or the reactivation of dormant malignant cells remains unknown and will require direct experimental and longitudinal clinical investigation.

Several limitations should be considered when interpreting these findings. Although all four PBMC datasets were derived from previously published studies, the criteria used to define PASC, and the approaches used for patient recruitment and longitudinal follow-up were not uniform across cohorts. In addition, differences in sample processing and sequencing platforms across studies may have contributed to the observed transcriptional variation. Consequently, the identification of the shared myeloid transcriptional signature among the 12 individuals from the Yin et al. cohort and CVD3 and CVD9 from the Li et al. cohort could, at least in part, reflect differences in cohort composition, patient ascertainment, or long-term study participation [8, 32].

Future studies should evaluate larger, independently recruited from PASC cohorts (that use scRNA seq analysis) using standardized clinical definitions and longitudinal sampling to determine the prevalence and stability of the identified transcriptional signature and whether it is associated with specific clinical manifestations, severity of the acute infection, or long-term outcomes. Of particular interest will be to determine whether this transcriptional subgroup is associated with subsequent cancer diagnoses, cancer progression, cancer recurrence, or other long-term clinical outcomes. Such studies could help determine whether the observed myeloid transcriptional alterations represent a biologically distinct post-infection myeloid phenotype and clarify their potential long-term consequences following SARS-CoV-2 infection [18].

## Materials and Methods

### Datasets used in this study

In this study, we analyzed publicly available single-cell RNA-sequencing (scRNA-seq) datasets of peripheral blood mononuclear cells (PBMCs) from four independent studies involving individuals with a history of SARS-CoV-2 infection. These datasets included (1) 12 individuals from Yin et al. [27], (2) 10 individuals, including those with longitudinally collected samples following SARS-CoV-2 infection, from Phetsouphanh et al. [28], (3) 8 individuals from the cohort reported by Li et al., including CVD3 and CVD9 [29], and (4) 8 individuals from Prazanowska et al. [26]. Together, these datasets represented 38 unique individuals, with repeated sampling at different time points available for some participants.

For individual-level gene-expression comparisons, gene-expression profiles of CD14+ monocytes from 10 healthy PBMC control samples (IVR2, IVR4, IVR10 from Thompson et al. [31], C1, C2, C4 from Amrute et al. [33], S5-Normal1, S13-Normal2, S14-Normal3, S19-Normal4 from Lee et al. [34]) were used as a common reference. Gene-expression profiles from each PASC individual were analyzed separately relative to the healthy control reference.

To investigate transcriptional similarities between circulating CD14+ monocytes and tumor-associated macrophages (TAMs), we compiled separate reference gene lists for angiogenic TAMs (Angio-TAMs) and lipid-associated TAMs (LA-TAMs) using published TAM-associated gene signatures reported by Ma et al. and Keremitçi et al. [23, 24]. The Angio-TAM and LA-TAM signatures were analyzed separately. A separate breast cancer tumor scRNA-seq dataset comprising TAMs from 8 tumor samples [30] was included for cross-dataset comparison of TAM-associated gene-expression patterns.

### scRNA-seq processing and CD14+ cell identification

Publicly available scRNA-seq datasets were processed using Cell Ranger (10x Genomics) with the human reference genome GRCh38, except for the dataset from Prazanowska et al., which was processed using the BD Rhapsody WTA Analysis Pipeline. For each individual sample, cell populations were annotated using Azimuth with the human PBMC reference dataset, regardless of the initial processing pipeline. Cells identified as CD14+ monocytes were then extracted from each sample and used in subsequent analyses. Gene-level count matrices generated by the respective processing pipelines were used for downstream gene-expression analyses.

### Individual-level gene-expression profiling

Gene-level counts from individual CD14+ monocyte samples were compared with the 10 healthy PBMC control samples. To quantify sample-level expression differences relative to healthy controls, edgeR was used for normalization and descriptive gene-expression comparisons rather than formal differential expression testing. Gene-level counts were normalized using the trimmed mean of M-values (TMM) method implemented in edgeR and transformed into log2 counts per million (logCPM) with a prior count of 1. For each gene, log2 fold change (log2FC) was calculated as the difference between the individual sample’s logCPM and the median logCPM of the same gene in the 10 healthy controls. These values represent individual-level expression differences relative to the healthy-control median rather than log2FC estimates derived from a conventional two-group differential expression model.

Robust z-scores were calculated using the median and median absolute deviation (MAD) of the healthy controls to assess individual-level gene-expression differences. To prevent excessively large robust z-scores resulting from small MAD values, a minimum MAD of 0.5 was applied to calculate stabilized robust z-scores. Genes showing increased expression relative to healthy controls were selected for subsequent analyses. Specifically, genes with log2FC > 1 and stabilized robust z-scores > 2 were selected, and their gene symbols were mapped to Entrez Gene identifiers.

A separate individual-level output table was generated for each of the 38 PASC individuals, containing normalized expression values, healthy-control reference values, log2FC, and robust z-scores. An example of this output for PID102 is provided in S1 Table. The individual-level output files were subsequently merged by gene symbol to generate a combined log2FC matrix for cross-sample comparisons and downstream figure analyses. Genes absent from an individual output file were assigned a value of 0 in the merged matrix. These zero values indicate that the corresponding genes were not present in the filtered individual-level output files, rather than necessarily representing measured log2FC values of zero.

### Heatmap and shared gene analysis

A heatmap was generated using R to compare individual CD14+ monocyte gene-expression profiles across the four SARS-CoV-2-related cohorts based on log2FC values relative to the healthy-control median. The top 50 genes with the highest mean log2FC values across the 12 individuals from the Yin et al. cohort (PASC12) were selected and displayed across individual samples from all four cohorts, including longitudinal samples collected at different time points. For gene-level statistical comparisons, the 12 individuals from PASC12 were compared with 26 individuals from the remaining three cohorts. For the Phetsouphanh et al. cohort, replicate log2FC values were averaged within each time point, followed by averaging across available time points to obtain one value per individual. Differences in log2FC values between PASC12 and the remaining 26 individuals were evaluated using a two-sided Wilcoxon rank-sum test, with p-values adjusted for multiple testing across all analyzed genes using the Benjamini-Hochberg method. The percentage of individuals with increased expression was calculated as the proportion of individuals with log2FC > 0 in each group. The complete gene-level comparison results are provided in **S2 Table**.

Shared genes between the 12 individuals from Yin et al. and CVD3 and CVD9 from Li et al. were identified using an UpSet analysis. Genes with log2FC > 2 in at least one individual from each group were considered shared and visualized using UpSet plots. This analysis identified 1,031 shared genes. In addition, a more stringent analysis was performed by manually filtering the individual-level log2FC matrix in Microsoft Excel. Genes were retained if they exhibited log2FC ≥ 2 in all 12 PASC individuals and both CVD3 and CVD9, while showing values of 0.00 in the analyzed log2FC matrix for the remaining six CVD individuals. This analysis identified 127 shared genes (**S4 Table**).

### Comparison with TAM-associated gene signatures

TAMs from eight breast cancer tumor samples were processed using the same 10x Genomics-based analysis workflow described above. For each breast cancer TAM sample, log2FC values were calculated relative to the median expression of CD14+ monocytes from the same 10 healthy PBMC controls used for the PASC samples. Angiogenic TAM (Angio-TAM) and lipid-associated TAM (LA-TAM) gene signatures were compiled from Ma et al. and Keremitçi et al. [23, 24]. Individual-level gene-expression profiles from the 12 individuals from the Yin et al. cohort (PASC12), CVD3 and CVD9, and the eight breast cancer TAM samples were compared separately with the Angio-TAM and LA-TAM gene signatures to identify overlapping genes. Genes were retained if they exhibited log2FC ≥ 2 in all 12 PASC individuals, CVD3, CVD9, and all eight breast cancer TAM samples. This analysis identified six Angio-TAM-associated genes and 13 LA-TAM-associated genes (**S5 and S6 Tables**). Heatmaps were generated using the ComplexHeatmap package in R to visualize individual log2FC values without additional scaling or z-score transformation for genes associated with the Angio-TAM and LA-TAM signatures across the 8 breast cancer TAM samples and the PASC 12/3/9 transcriptional subgroup.

### Gene Ontology enrichment analysis

A total of 17 unique genes were identified by combining six Angio-TAM-associated genes and 13 LA-TAM-associated genes that met the log2FC ≥ 2 criterion across all 12 PASC individuals, CVD3, CVD9, and eight breast cancer TAM samples. Two genes (SPP1 and NR1H3) were shared between the Angio-TAM and LA-TAM gene sets and were counted only once. Gene Ontology (GO) enrichment analysis was performed using the clusterProfiler package in R, focusing on Biological Process (BP) terms. P-values were adjusted using the Benjamini–Hochberg method and GO terms with adjusted p-values < 0.05 were considered statistically significant, resulting in 201 enriched GO BP terms. Enriched GO terms were summarized into five broad biological themes with AI assistance to facilitate interpretation and visualization of the enrichment results.

## Data Availability

All scRNA-seq datasets analyzed in this study are publicly available in the NCBI Gene Expression Omnibus (GEO) database under the following accession numbers: GSE166992 (Thompson et al.), GSE192391 (Amrute et al.), GSE149689 (Lee et al.), GSE190870 (Liu et al.), GSE265753 (Prazanowska et al.), GSE235050 (Yin et al.), GSE262861 (Phetsouphanh et al.), and GSE263817 (Li et al.).

## Acknowledgments

We thank the UAB Information Technology Research Computing group for providing high-performance computing resources and technical support for the bioinformatics analyses. We also thank the Heersink School of Medicine for its support of this study.

## Author contributions

H.K. and C.D.M. conceived the study. H.K. performed the bioinformatics analyses of the sequencing datasets. H.K. and C.D.M. wrote the manuscript. Both authors reviewed and approved the final manuscript.

## Declaration of interests

The authors declare no competing interests.

## Notes

### Competing Interest Statement

The authors have declared no competing interest.

